# Functional screening of culturable wheat-stubble-associated microorganisms identifies lignocellulose-associated activities, growth inhibition of *Fusarium pseudograminearum* and post-heat recovery

**DOI:** 10.64898/2026.12.26.776237

**Authors:** Leela Rizal, Simon Law, Avinash Karpe, Katia Taylor, Kristy Lam, Vincent Nowak, Tim Rhodes, Mohamed Cassim Mohamed Zakeel, Luke Barrett, Susan Sprague

## Abstract

Wheat stubble retention supports soil health but also favours the persistence of *Fusarium pseudograminearum*, the causal agent of *Fusarium* crown rot. Microbial lignocellulose degraders with antagonistic activity against *F. pseudograminearum* (*Fp*) could improve stubble and disease management, yet their functional diversity and heat resilience remain poorly understood. We isolated 194 bacterial and 45 fungal isolates at Day 0 and Day 98 of a soil–stubble microcosm experiment and identified them using 16S rRNA gene and ITS region. All isolates underwent plate-based lignocellulose screening, followed by quantitative enzyme validation of selected isolates. All isolates were subsequently screened for growth inhibition of *Fp* on potato dextrose agar (PDA) and wheat stubble agar (WSA). Selected fungal antagonists and *Fp* were evaluated for mycelial growth during heat exposure and subsequent recovery. *Bacillus* and *Pseudomonas* predominated among bacteria, and *Fusarium* and *Trichoderma* among fungi, with recovery increasing for *Bacillus* and *Trichoderma* but declining for *Pseudomonas* and *Fusarium* by Day 98. Genus-level recovery frequency showed no significant correlation with lignocellulose-associated activities. Less frequently recovered isolates exhibited both specialist and generalist activity profiles. Enzyme assays validated 97% of plate phenotypes. Strong fungal antagonism declined from 75% on PDA to 27% on WSA (*P* < 0.001), with less effect on bacteria. Selected *Trichoderma* and *Penicillium* isolates showed greater recovery than the pathogen after exposure to 40 and 50 °C. These findings highlight the functional diversity, nutrient-dependent antagonism and thermal resilience of wheat-stubble-associated microorganisms, supporting their potential for integrated stubble and disease management in conservation agriculture.

**Highlights:**

1. Stubble-based media and heat enrichment recovered potential degraders.
2. Microbial recovery frequency poorly predicted lignocellulose-associated activity.
3. Strong degraders exhibited specialist and generalist activity profiles.
4. Nutritional conditions influenced *Fusarium pseudograminearum* inhibition.
5. Fungal antagonists recovered faster than *F. pseudograminearum* following heat stress.

## 1. Introduction

Retaining crop residues provides important agronomic and environmental benefits, including reduced soil erosion, improved soil moisture conservation, greater organic carbon inputs and enhanced nutrient cycling and soil microbial activity (Hoyle and Murphy, 2006; Dong et al., 2025). However, retained stubble also acts as a long-term reservoir for stubble-borne pathogens, allowing them to carry over between seasons and increasing disease pressure on subsequent susceptible crops (Taylor et al., 2026). For example, *F. pseudograminearum* (*Fp*), the causal agent of the economically damaging *Fusarium* crown rot (FCR), persists for several years in intact wheat stubble (Petronaitis et al., 2022). The fate of both residues and residue-borne pathogens is largely determined by the microbial communities that colonise residues at the soil surface, which drive decomposition and may compete with or suppress pathogens.

Globally, ∼5.3 billion tonnes of crop residues are generated annually (Shinde et al., 2022; Kadian et al., 2024). Australia produces >40 million tonnes of grain crop stubble annually, much of it from wheat-based systems (Thomas et al., 2021). The retention of intact stubble from harvest through to planting of the subsequent crop has increased in Australian grain production systems, from 43% of cropped area in 2011 to 57% in 2021 (Umbers, 2021). Managing retained stubble therefore requires approaches that maintain its soil conservation benefits while potentially reducing pathogen persistence (Swan et al., 2024).

Crop residues retained on the soil surface represent an oligotrophic and often environmentally stressful habitat. Resident microorganisms in wheat stubble must therefore contend with nutritional and environmental constraints. Wheat stubble is a chemically and structurally complex lignocellulosic substrate composed predominantly of cellulose microfibrils embedded within a hemicellulose matrix and reinforced by the phenolic polymer lignin (Hu et al., 2026). The structural organisation of these components limits their accessibility to microbial enzymes, while the relatively low availability of nutrients such as nitrogen may further constrain microbial growth and activity (Taylor et al., 2026). Surface-retained residues are also exposed to broad fluctuations in temperature and moisture, including prolonged periods of desiccation and intermittent opportunities for microbial growth following rainfall (Taylor et al., 2026). Furthermore, the physical and chemical characteristics of residues change as decomposition progresses, altering the availability of resources and the conditions under which microorganisms interact. Successful colonisation, persistence and activity within this dynamic habitat therefore likely depend on a combination of microbial traits associated with resource acquisition, substrate utilisation, competitive ability and resilience to environmental stress.

The structural complexity and changing resource availability of wheat stubble may favour a diversity of microbial resource-use strategies. These may range along a continuum from relatively broad substrate utilisation (generalists) to more specialised degradation capabilities (specialists). Microorganisms towards the generalist end of this continuum may possess broader enzymatic repertoires that enable utilisation of diverse substrates under changing resource conditions, potentially at the expense of efficiency on particular substrates (Chen et al., 2025). In contrast, relatively specialised microorganisms may exhibit greater degradative capacity for certain substrates, with their realised performance depending on substrate availability and environmental conditions (Allison et al., 2014; Rizal et al., 2015; Guseva et al., 2024). The relative advantages of different resource-use strategies may also change as decomposition progresses. The availability of soluble carbohydrates and accessible polysaccharides during the early stages of decomposition may favour microorganisms capable of rapid colonisation and resource acquisition (Boddy and Hiscox, 2016; Chen et al., 2025), whereas the progressive depletion of these resources may increase the relative importance of microorganisms capable of degrading more recalcitrant structural components, including crystalline cellulose and lignin (Chen et al., 2025). Residue decomposition may therefore depend on the complementary and temporally varying contributions of microorganisms with different functional characteristics.

In addition to their capacity to acquire and utilise resources, the ecological success of stubble-associated microorganisms may depend on their ability to compete with other microorganisms, including plant pathogens, for space and resources (Kerdraon et al., 2019).

Mechanisms of microbial competition include the production and release of antimicrobial metabolites and volatile organic compounds, as well as siderophores that primarily mediate microbial competition for iron (Jayaraman et al., 2021). Among stubble-associated microorganisms, *Trichoderma* and *Streptomyces* are particularly relevant because of their potential to combine lignocellulose-associated activity with pathogen suppression. Members of both genera produce extracellular lignocellulolytic enzymes involved in wheat-straw decomposition (Hernández et al., 2001; Zhu et al., 2025) and exhibit antagonistic activity against phytopathogenic fungi, including *F. pseudograminearum* (O’Sullivan et al., 2021; Stummer et al., 2022). However, these functional capabilities can vary considerably among isolates, even within the same genus. In addition, the level of antagonism can depend on the nutritional status of the substrate (Lakhesar et al., 2010). Whether degradation-associated activity and pathogen antagonism consistently coincide within individual stubble-associated bacteria and fungi therefore remains insufficiently resolved.

The contribution of stubble-associated microorganisms to decomposition and competitive interactions also depends on their ability to withstand environmental stress. Temperature is an important determinant because growth and thermal tolerance vary within and among species (Singh et al., 2009; Rizal et al., 2014). In Australian grain production systems, surface-retained wheat stubble is exposed to substantial daily and seasonal fluctuations in temperature, including periods of extreme heat during summer fallow. Such fluctuations can influence the microorganisms and pathogens persisting in infected stubble between cropping seasons. For example, optimal *Fp* growth is at 20–25 °C, with markedly reduced growth above 30 °C (Singh et al., 2009). However, reduced growth at elevated temperatures does not necessarily indicate an inability to survive heat exposure and recover afterwards.

Distinguishing between thermal sensitivity during growth and the capacity to recover following thermal stress is therefore important for understanding microbial persistence within surface-retained residues. Of particular interest is whether thermal resilience coincides with lignocellulose-degrading and antagonistic capabilities in individual microorganisms.

Understanding how these functional characteristics are distributed among stubble-associated microorganisms requires approaches that connect microbial diversity and functional potential with phenotyping. Advances in culture-independent approaches, including DNA-metabarcoding, metagenomics and metatranscriptomics, have greatly improved the resolution and understanding of microbial diversity and interactions, functional potential, and gene expression. However, these approaches do not directly establish the physiological capabilities or functional performance of individual microorganisms under defined environmental conditions, including resilience to environmental stressors. Culture-based isolation and functional characterisation enable direct assessment of agriculturally relevant traits, including lignocellulose-activities, enzyme production, pathogen antagonism and tolerance to environmental stress. Integrating molecular approaches with culture-based functional characterisation therefore bridges the gap between predicted microbial functions and experimentally validated traits (Clagnan et al., 2024).

The objective of this study was to investigate functional diversity among culturable bacteria and fungi associated with wheat stubble and surrounding soil, with a particular focus on traits relevant to resource utilisation, pathogen antagonism and environmental resilience. A range of isolation substrates and culture conditions was used to recover microorganisms with diverse functional characteristics. Specifically, we characterised their lignocellulose-associated activities, assessed antagonism against *Fp* under contrasting culture conditions, and evaluated selected fungal antagonists for thermal sensitivity and post-heat recovery.

Together, these assessments were used to investigate variation in ecologically relevant functional traits and the extent to which these traits co-occur within individual isolates. This understanding provides a basis for function-guided selection of microorganisms with potential applications in residue management and integrated disease management in conservation agriculture (CA).

## 2. Materials and methods

Culturable wheat-stubble- and soil-associated bacteria and fungi were screened for lignocellulose-associated activities and growth inhibition of *Fp*, while selected fungal antagonists were assessed for post-heat recovery. The experimental workflow is summarised in Fig. 1.

**Fig. 1.**
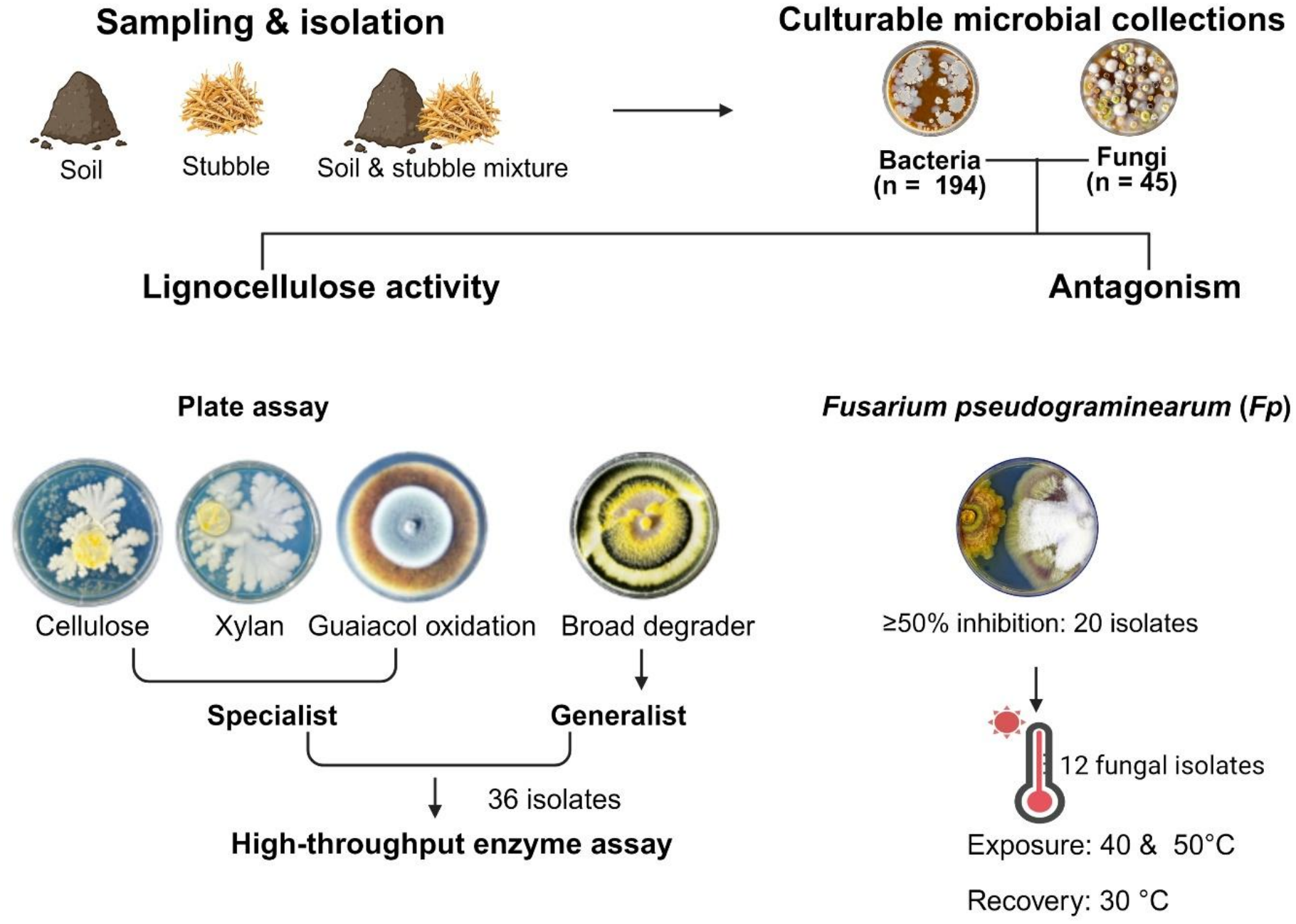
Schematic overview of microbial isolation and screening for lignocellulose-associated activities and antagonism against *Fusarium pseudograminearum* (*Fp*). Guaiacol oxidation was used as an indirect indicator of ligninolytic activity. Selected specialist and generalist isolates underwent quantitative enzyme validation, while selected fungal antagonists were assessed for growth during heat exposure at 40 and 50 °C and subsequent recovery at 30 °C.

### 2.1. Sample collection and microcosm incubation

Wheat stubble and soil were collected from two locations in New South Wales, Australia, as substrates for the isolation of culturable microorganisms. Wheat stubble was collected after grain harvest from FCR trials at Narrabri (30.3296° S, 149.7814° E) and surface soil (0–15 cm) was collected from a commercial field near Monteagle (34.1896° S, 148.3440° E) that had received no fungicide, tillage or fertiliser in the preceding two years. Stubble was threshed and sieved through a 5 mm mesh. Soil was dried at 35 °C for 24 h, crushed and sieved through a 2 mm mesh using a modified method of Kirkby et al. (2016). Soil (80 g) and stubble (1 g) were combined in a 250 mL beaker to form the soil–stubble mixture. A 1 g subsample from each replicate (soil, stubble and soil–stubble mixture; *n* = 3 per substrate) was collected at Day 0 and stored at −80 °C until microbial isolation.

Soil (80 g) and wheat stubble (1 g) were combined in 250-mL beakers to establish three replicate microcosms (*n* = 3) for assessing changes in culturable microbial functions during stubble decomposition. Soil moisture was adjusted to 70% field capacity with distilled water, and the mixture was homogenised (Rizal et al., 2016). Microcosms were placed in sealed 1-L Mason jars containing water-filled beakers and incubated in darkness at 30 °C for 98 d. Soil moisture was monitored gravimetrically and replenished as needed, with microcosms remixed weekly. After incubation, a 1 g subsample was collected from each microcosm as a Day 98 sample and stored at −80 °C until microbial isolation.

### 2.2. Heat treatment and microbial isolation

Day 0 samples (soil, stubble and soil–stubble mixture) were processed separately from Day 98 samples to minimise cross-contamination (Rizal et al., 2024). Each sample (1 g) was suspended in sterile saline (10 mL; 0.85% w/v NaCl), shaken (180 rpm, 1 h) and briefly vortexed. Aliquots (10 µL) were streaked onto large agar plates (150 mm diameter × 20 mm depth) to facilitate isolation of morphologically distinct microorganisms. Seven bacterial and six fungal media were used (Table S1), adapting Rizal et al. (2016). Fungal media contained chloramphenicol, streptomycin sulphate and ampicillin (1:1:1; 100 µL L⁻¹). Two isolation conditions were used: (i) standard at 30 °C (28 bacterial and 24 fungal plates) and (ii) heat enrichment of 28 bacterial plates at 80 °C for 10 min with nalidixic acid supplementation (100 µL L⁻¹) and 24 fungal plates at 50 °C for 36 h. Nalidixic acid was added to favour the recovery of Gram-positive bacteria. Plates were enclosed with moistened tissues during heat exposure to prevent desiccation. All 104 plates were subsequently incubated at 30 ± 2 °C, L:D 12:12 h and 50% RH for 21 d.

### 2.3. Isolate selection, purification and morphology

Microbial recovery was recorded by substrate, isolation medium, temperature treatment and sampling time. Colonies were selected to maximise morphological diversity while minimising duplication. For plates with ≤20 colonies, all distinct morphotypes were selected (Davis et al., 2005); for plates with >20 colonies, representative morphotypes were selected across grid positions based on colony size, shape, pigmentation, texture, margins, elevation and growth pattern. One representative of each morphotype was retained per isolation condition, while similar morphotypes from different conditions were retained separately to preserve their isolation origin. Selected colonies were purified by three successive subcultures, assigned unique identifiers and counted once per condition (Table 1).

**Table 1.** Number of culturable bacterial and fungal isolates across isolation media, temperature treatments and sampling times (Day 0 and Day 98). Values represent distinct isolates retained after morphological selection and purification.

| **Kingdom** | **Medium<sup>a</sup>** | **Temperature treatment<sup>b</sup> (°C)** | **Day 0<sup>c</sup>** | **Day 98<sup>d</sup>** | **Total** |
|---|---|---|---|---|---|
| **Bacteria** | WSA | 30 | 18 | 7 | 25 |
|  |  | 80 | 5 | 1 | 6 |
|  | NWSA | 30 | 29 | 9 | 38 |
|  |  | 80 | 8 | 10 | 18 |
|  | CMCA | 30 | 10 | 5 | 15 |
|  |  | 80 | 10 | 7 | 17 |
|  | LBA | 30 | 17 | 10 | 27 |
|  |  | 80 | 2 | 2 | 4 |
|  | LCA | 30 | 8 | 2 | 10 |
|  |  | 80 | 7 | 1 | 8 |
|  | PSDA | 30 | 7 | 6 | 13 |
|  |  | 80 | 8 | 1 | 9 |
|  | JA | 30 | 2 | 2 | 4 |
|  |  | 80 | 0 | 0 | 0 |
| Total |  |  | **131** | **63** | **194** |
| **Fungi** | WSA | 30 | 0 | 0 | 0 |
|  |  | 50 | 7 | 1 | 8 |
|  | NWSA | 30 | 12 | 1 | 13 |
|  |  | 50 | 1 | 5 | 6 |
|  | CMCA | 30 | 2 | 2 | 4 |
|  |  | 50 | 1 | 1 | 2 |
|  | MEA | 30 | 1 | 0 | 1 |
|  |  | 50 | 0 | 0 | 0 |
|  | PDA | 30 | 4 | 3 | 7 |
|  |  | 50 | 2 | 0 | 2 |
|  | SDA | 30 | 2 | 0 | 2 |
|  |  | 50 | 0 | 0 | 0 |
| Total |  |  | **32** | **13** | **45** |
| **Overall total** |  |  | **163** | **76** | **239** |

<sup>a</sup>WSA, wheat stubble agar; NWSA, nitrogen supplemented wheat stubble agar; CMCA, carboxymethyl cellulose agar; LBA, Luria–Bertani agar; LCA, lignocellulose agar; PSDA, pseudomonas dextrose agar; JA, Jensen’s agar; MEA, malt extract agar; PDA, potato dextrose agar; SDA, Sabouraud dextrose agar. <sup>b</sup> Standard isolation, 30 °C; bacterial heat treatment, 80 °C for 10 min; fungal heat treatment, 50 °C for 36 h. All plates were subsequently incubated at 30 ± 2 °C. <sup>c</sup>Day 0: soil, wheat stubble and soil–stubble mixtures; <sup>d</sup>Day 98: soil–stubble mixtures.

For macroscopic characterisation, 5-mm agar plugs from one-week-old cultures were placed centrally on cellulose agar (bacteria) or PDA (fungi) plates (14 mm × 90 mm; *n* = 3 per isolate) and incubated at 30 ± 2 °C, L:D 12:12 h and 50% RH. Bacterial colony morphology was examined after 14 d using a stereomicroscope, while fungal growth and pigmentation were assessed after 7 d using standard colour references (Kornerup and Wanscher, 1967; Smithe, 1981). For microscopic characterisation, slide cultures were prepared following Rizal et al. (2024, 2026). Agar blocks (∼2 cm²) from bacterial Luria–Bertani agar (LBA) or fungal PDA cultures were placed on glass slides, overlaid with coverslips and incubated in moist Petri dishes at 30 °C for 3 d in triplicate. Bacterial cell arrangement, filamentous growth and spore-associated structures, and fungal hyphae, conidiophores and conidia were examined using an Olympus UX21LED compound microscope. Bacterial Gram staining followed Beveridge (2001), using *Streptomyces* sp. and *Pseudomonas* sp. as Gram-positive and Gram-negative references, respectively. For short-term preservation, bacterial cultures (200 µL in 1 mL LB broth) and fungal mycelial plugs (five 5-mm plugs in 1 mL sterile water) were stored in 2-mL cryogenic vials at 4 °C, following Rizal et al. (2017). For long-term preservation, equivalent quantities were stored in 20% (v/v) glycerol at −80 °C in the CSIRO Sustainable Disease Management culture collection, Black Mountain, Canberra, Australia.

### 2.4. Molecular identification and taxonomic assignment

Genomic DNA was extracted from 194 bacterial and 45 fungal isolates cultured on LBA and PDA, respectively, at 30 ± 2 °C for 2–14 d, using the DNeasy PowerPlant Pro Kit (Qiagen, Cat. No. 12888-100). DNA purity and concentration were assessed using a NanoDrop ND-1000 spectrophotometer. Bacterial 16S rRNA genes were amplified using primers 27F (5′-AGAGTTTGATCCTGGCTCAG-3′) and 1492R (5′-GGTTACCTTGTTACGACTT-3′), and fungal internal transcribed spacer (ITS) regions using ITS1 (5′-TCCGTAGGTGAACCTGCGG-3′) and ITS4 (5′-TCCTCCGCTTATTGATATGC-3′) (White et al., 1990). PCR reactions (20 µL) contained 4 µL of 5× Phire Reaction Buffer, 0.5 µL of each primer (10 µM), 0.5 µL of dNTP mix (10 mM each), 0.5 µL of Phire HotStart II DNA polymerase (Thermo Fisher Scientific), 1 µL of template DNA and nuclease-free water.

Positive and no-template controls were included. Amplification comprised 98 °C for 3 min, followed by 30 cycles of 98 °C for 10 s, 55 °C for 10 s and 72 °C for 30 s, with final extension at 72 °C for 5 min. Amplicons were verified on 1% (w/v) agarose gels, purified using ExoSAP-IT (Thermo Fisher Scientific) and bidirectionally Sanger sequenced at the Australian Genome Research Facility (AGRF), Sydney, Australia. Sequences were quality-checked, assembled and edited in Geneious Prime v2026.0.2. Preliminary taxonomic assignments were obtained using BLASTn against the NCBI nucleotide database, prioritising type-strain references where available. Bacterial 16S rRNA sequences were grouped by phylum (Pseudomonadota, Bacillota, Actinomycetota, Bacteroidota and Mycoplasmatota), while fungal ITS sequences were analysed together. Related GenBank references, including type strains where available, were included in each dataset. Sequences were aligned using MUSCLE (Edgar, 2004), trimmed to homologous regions and analysed using maximum likelihood in W-IQ-TREE (Trifinopoulos et al., 2016). Branch support was assessed using 1,000 ultrafast bootstrap replicates (Hoang et al., 2018), and trees were visualised using FigTree v1.4.3. Final taxonomic assignments combined sequence similarity and phylogenetic placement, with species-level identification limited by marker resolution.

### 2.5. Plate-based screening of lignocellulose-associated activity

All 239 isolates and *Fusarium pseudograminearum* (*Fp*; CSIRO CS3096, labelled *Fp* 46 in figures; Gardiner et al., 2012) were screened for cellulose and xylan hydrolysis (Teather and Wood, 1982; Meddeb-Mouelhi et al., 2014) and guaiacol oxidation as an indirect indicator of lignin-associated activity (Chakraborty et al., 2000). Three agar plugs (5 mm) per culture were suspended in 10 mL sterile water and standardised to ∼1 × 10⁹ cells or spores mL⁻¹.

Aliquots (5 µL; n = 5) were inoculated onto assay media and incubated at 30 ± 2 °C, L:D 12:12 h and 50% RH for 7 d, with uninoculated controls. Cellulose and xylan hydrolysis were detected using 0.1% Congo red (30 min), followed by destaining with 1 M NaCl; guaiacol oxidation was indicated by orange-brown zones. Activity-zone widths were measured from the colony margin to the outer edge of the reaction zone (mm) (Pečiulytė, 2007). Active isolates were retested twice using fresh media and inocula (*n* = 5 per retest). Based on mean activity zone widths and ecological niche-breadth concepts (Gubry-Rangin et al., 2024), generalists were defined by ≥35 mm across all three assays and specialists by ≥40 mm in one assay, corresponding to the upper 7–9% and 3–5% of initial screening values, respectively.

These thresholds were retained for retesting. Subsequently, 19 bacterial and 17 fungal isolates, together with *Fp* CS3096, underwent quantitative enzyme validation.

### 2.6. Quantitative enzyme activity assays

#### 2.6.1. Wheat-stubble submerged fermentation

Wheat stubble (stem, leaf, chaff and crown) was collected near Monteagle, NSW (Section 2.1), dried at 40 °C for 72 h, milled (Thomas Wiley Mill, Thomas Scientific, USA), sieved to ∼900 µm, gamma-irradiated (50 kGy; ChemCentre, Australia) and dried at 65 °C for 48 h. Sterility was confirmed by the absence of growth on PDA and WSA after 14 d at 30 ± 2 °C. For each of the 37 isolates, 2 g of processed wheat stubble was transferred into five replicate sterile 50-mL mini-bioreactors (Corning, Cat. No. 431720, USA). Each bioreactor received 25 mL of mineral medium adapted from the American Association of Textile Chemists and Colorists (AATCC) formulation (Karpe et al., 2017), with nutrient supplementation informed by Kirkby et al. (2016). The formulation was previously tested in a 25-day wheat-stubble pilot study, during which microbial growth and enzyme activity were maintained. The medium comprised (mg L⁻¹): NH₄NO₃, 0.05732; KH₂PO₄, 0.01758; MgSO₄, 0.03064; FeCl₃, 0.10; yeast extract, 0.006; CaCl₂·2H₂O, 0.06; urea, 2.00; and MgCl₂, 0.50. The pH was adjusted to 6.0 using NaOH before autoclaving at 121 °C, following pilot testing adapted from Rizal et al. (2014).

Bacterial and fungal inocula from 37 isolates were prepared according to their growth rates and standardised to approximately 1 × 10⁹ cells or spores mL⁻¹, respectively (Section 2.5). Each bioreactor received 1 mL of standardised inoculum or sterile water (five uninoculated controls), was randomised and incubated at 30 ± 2 °C, L:D 12:12 h and 50% RH for 12 d. After fermentation, citrate buffer (5 mL; 0.05 M, pH 4.5) was added to each bioreactor and the contents were vortexed. For spectrophotometric analysis, samples were centrifuged (3,000 rpm, 5 min, 4 °C; Eppendorf 5810 R, Germany) and passed through a 100-µm cell strainer. Supernatants (1.5 mL) were filtered through 96-well filtration plates (Millipore Sigma, USA), collected in 2-mL plates and stored at −20 °C.

#### 2.6.2. High-throughput quantification of enzyme-associated assays

High-throughput 96-well microplate assays were developed and optimised to quantify cellulase- and xylanase-associated hydrolytic activities and laccase-associated oxidative activity using guaiacol oxidation, adapting Ghose (1987), Rezaei et al. (2011) and Margot et al. (2013), respectively. For cellulase, fermentation supernatant (100 µL; *n* = 5) was incubated with Whatman No. 1 filter-paper discs (5 mm; ∼2 mg) at 50 °C for 60 min, followed by the addition of 3,5-dinitrosalicylic acid (DNSA; 100 µL). For xylanase, supernatant (100 µL; n = 5) was incubated with birchwood xylan (30 µL; 1% w/v) at 50 °C for 5 min, followed by the addition of DNSA (70 µL). Both reactions were heated in 96-well Hard-Shell PCR plates (Bio-Rad, USA) using a T100 Thermal Cycler (Bio-Rad, USA) at 100 °C, for 5 min, cooled and clarified through 96-well silica spin-column plates. Absorbance was measured at 540 nm using a SPECTROstar Nano microplate reader (BMG Labtech, Germany). Blank-corrected reducing sugars were quantified using cellobiose (0.1–5 mg mL⁻¹) and xylose (0.1–1 mg mL⁻¹) standard curves, respectively, and expressed as equivalents (mg mL⁻¹) in the final reaction mixture after dilution correction. For laccase-associated guaiacol oxidation, supernatant (20 µL; n = 5) in citrate buffer (0.05 M, pH 4.5) was mixed with guaiacol (100 µL; 0.5 mM) and incubated for 60 min. Oxidation was quantified as blank-corrected absorbance at 470 nm (A₄₇₀). Enzyme validation profiles followed established screening approaches (Florencio et al., 2012; Meddeb-Mouelhi et al., 2014). Empirical biochemical thresholds (Fig. S3) required specialists to produce ≥2.5 mg mL⁻¹ of cellobiose or xylose equivalents in the corresponding hydrolytic assay and generalists ≥1.5 mg mL⁻¹ in both hydrolytic assays. Guaiacol oxidation was assessed separately using blank-corrected absorbance at 470 nm (A₄₇₀).

### 2.7. Antagonism against Fusarium pseudograminearum

All 239 isolates were screened for antagonism against *Fp* using dual-culture assays adapted from Makhlouf et al. (2023) (Fig. 1). *Fusarium pseudograminearum* (CSIRO CS3096) was maintained on PDA at 4 °C as the reference pathogen. Isolates and *Fp* were cultured in potato dextrose broth (PDB) and wheat stubble broth (WSB) for PDA and WSA assays, respectively (150 rpm, 30 ± 2 °C, L:D 12:12 h and 50% RH for 7 d). Bacterial and fungal inocula were standardised to ∼1 × 10⁹ cells mL⁻¹ and spores mL⁻¹, respectively (Section 2.5). For bacterial assays, 10 µL of bacterial suspension was streaked 1 cm from the plate edge (90 mm diameter), followed by 10 µL of *Fp* suspension at the opposite edge after 48 h. For fungal assays, 10 µL each of antagonist and *Fp* suspensions were inoculated simultaneously at opposite edges. Dual cultures, antagonist-only and *Fp*-only controls (n = 5) were incubated at 25 ± 2 °C, L:D 12:12 h and 50% RH for 12 d. When *Fp* reached the opposite plate edge in pathogen-only controls, plates were photographed (Canon EOS 90D), and *Fp* radial growth towards the antagonist was measured using ImageJ v1.54f. Percentage inhibition was calculated as IR (%) = [(R₁ − R₂)/R₁] × 100, where R₁ and R₂ represent *Fp* radial growth in pathogen-only controls and dual cultures, respectively. Isolates exhibiting ≥50% inhibition on WSA at 25 °C were retested at 25 ± 2 and 30 ± 2 °C, L:D 12:12 h and 50% RH for 12 d (n = 5). Those maintaining ≥50% inhibition were classified as strong antagonists (Zhao et al., 2022).

### 2.8. Mycelial growth during heat exposure and post-heat recovery

Twelve fungal antagonists belonging to *Trichoderma*, *Penicillium* and *Fusarium*, each exhibiting ≥50% inhibition of *Fp* on WSA at both 25 and 30 ± 2 °C, were selected for thermal-stress assays adapted from Rizal et al. (2022) (Fig. 1). Mycelial growth on WSA was assessed separately during heat exposure and recovery, rather than through direct antagonism assays, as restricted *Fp* growth at elevated temperatures could confound inhibition measurements (Delli Compagni et al., 2026). Each antagonist and *Fp* was centrally inoculated onto WSA using standardised spore suspensions (1 × 10⁹ spores mL⁻¹, *n* = 5 per isolate and temperature; Section 2.5). Plates enclosed with moistened filter paper were incubated at 30 ± 2 °C (control), 40 ± 2 °C or 50 ± 2 °C, L:D 12:12 h and 50% RH for 3 d, followed by 5 d at 30 ± 2 °C under the same conditions. Colony diameters were measured on days 3 and 8 using ImageJ v1.54f. Colony diameter expansion rates (mm d⁻¹) were calculated as D₃/3 during exposure and (D₈ − D₃)/5 during recovery, where D₃ and D₈ represent colony diameters on days 3 and 8, respectively. For the 30 °C control, days 3–8 represented continued growth rather than post-heat recovery.

### 2.9. Statistical analysis

Statistical analyses were performed in R v4.6.0. Plate-based lignocellulose activities among generalists and cellulose-, xylan- and guaiacol-oxidising specialists were compared using Kruskal–Wallis tests followed by Dunn’s post-hoc tests. Composite activity scores were calculated as the mean of three standardised activity values per isolate and averaged by genus. Genus-level recovery frequency and composite activity scores were correlated separately for bacteria and fungi using Pearson’s correlation. Differences in the proportion of strong antagonists (≥50% inhibition) between PDA and WSA at 25 °C were tested separately for bacteria and fungi using McNemar’s exact test. Temperature-dependent inhibition at 25 and 30 °C was compared separately for bacterial and fungal antagonists using paired Wilcoxon signed-rank tests. Relative fungal growth during heat exposure and subsequent recovery following exposure to 40 and 50 °C were assessed using Pearson’s correlation analyses. Thermal responses were summarised descriptively, and colony diameter expansion rates during heat exposure and recovery were analysed separately by two-way ANOVA (isolate × temperature; 13 isolates × 3 temperatures: 30, 40 and 50 °C), including their interaction. Post-50 °C recovery rates were compared between each antagonist and *Fp* using two-sided Welch’s *t*-tests (*n* = 5 plates per isolate), with 12 *P*-values adjusted using Holm’s method.

## 3. Results

### 3.1. Recovery of culturable microbes across isolation conditions

A total of 239 isolates (194 bacteria and 45 fungi) were recovered across sampling times, substrates, isolation media and temperature treatments (Table 1). Of these, 163 isolates (131 bacteria and 32 fungi) were recovered from soil, wheat stubble and soil–stubble mixtures at Day 0, and 76 isolates (63 bacteria and 13 fungi) from soil–stubble mixtures after 98 days of incubation. Stubble-based media (NWSA, WSA) recovered 114 isolates (87 bacteria, 27 fungi) versus 125 (107 bacteria, 18 fungi) on other commonly used isolation media: CMCA, JA, LBA, LCA, MEA, PDA, PSDA and SDA (Table 1). Nitrogen supplemented wheat stubble agar (NWSA) yielded the most bacteria (56) and fungi (19). Standard isolation yielded more bacteria (132 vs 62) and fungi (27 vs 18) than heat enrichment. However, no isolates were recovered following heat enrichment on JA, MEA or SDA, whereas all eight fungal isolates on WSA were recovered exclusively following heat enrichment.

### 3.2. Taxonomic diversity and temporal recovery

Molecular identification revealed 36 bacterial genera across five phyla and nine fungal genera within Ascomycota (Fig. 2). Among bacteria, *Bacillus* (31), *Pseudomonas* (23) and *Stenotrophomonas* (18) collectively comprised 37% of isolates, while 15 genera represented by single isolates constituted 8%. Among fungi, *Fusarium* (15), *Trichoderma* (9) and *Clonostachys* (8) collectively comprised 71% of isolates, whereas *Cladosporium*, *Dichotomopilus* and *Purpureocillium* each had one representative. Gram-positive recovery in soil–stubble mixtures increased from 28% (Day 0) to 54% (Day 98), while Gram-negative recovery declined from 72% to 46%. Heat enrichment yielded predominantly Gram-positive isolates (95%), contrasting with Gram-negative predominance (78%) under standard isolation. Fungal recovery shifted between sampling days, with *Fusarium* declining (38% to 23%) and *Trichoderma* increasing proportionally (16% to 31%). Interestingly, *Clonostachys* was recovered exclusively at Day 0, whereas *Humicola* appeared only at Day 98.

**Fig. 2.**
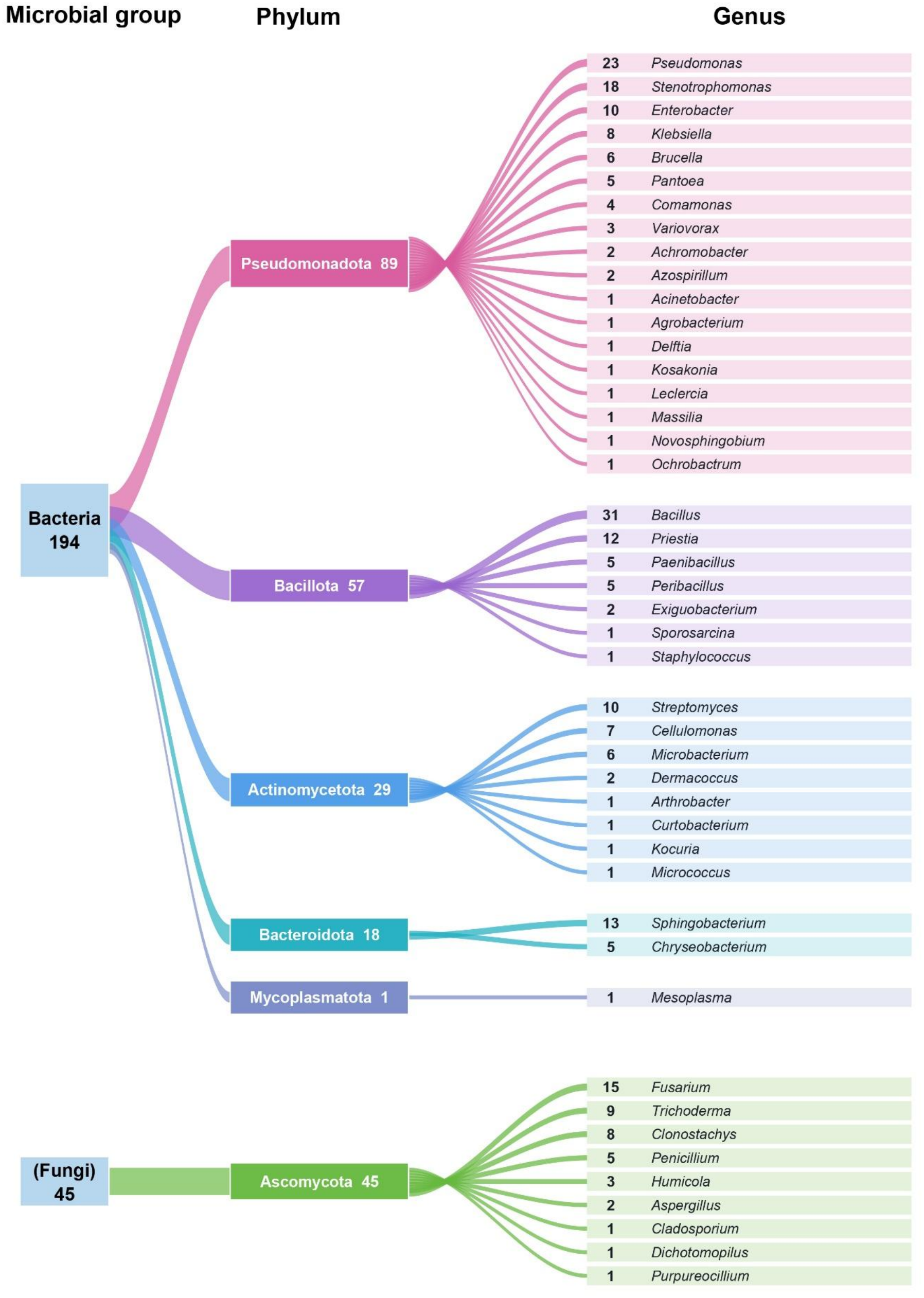
Taxonomic distribution and recovery frequency of 194 bacterial and 45 fungal isolates. Bacteria were identified using 16S rRNA gene sequencing and fungi using ITS region sequencing. Numbers indicate isolates recovered per taxon.

### 3.3 Lignocellulose-associated activity

Plate-based lignocellulose-associated activity varied among isolates, with fungi showing greater mean cellulose hydrolysis (22.8 vs 15.3 mm), xylan hydrolysis (21.6 vs 16.4 mm) and guaiacol oxidation (18 vs 9.9 mm) than bacteria. Hydrolysis activities generally exceeded oxidative activity in both groups, with the largest fungal–bacterial difference observed for guaiacol oxidation (Figs. 3A and 4A). Among bacteria, activities varied within genera. *Streptomyces* 192b and 193b showed ≥35 mm across all assays, whereas 171b and 174b showed strong xylan hydrolysis (40–41 mm) and 194b guaiacol oxidation (41 mm). Similarly, *Bacillus* 164b and 188b exhibited strong cellulose hydrolysis, 179b and 170b xylan hydrolysis (40–41 mm in both assays), and 168b guaiacol oxidation (40 mm). Among the 15 single-isolate genera, *Curtobacterium* and *Kosakonia* showed relatively greater xylan and cellulose hydrolysis, respectively, although both remained below 35 mm (Fig. 3A). Among fungi, the three most frequently recovered genera (*Fusarium*, *Trichoderma* and *Clonostachys*) exhibited contrasting lignocellulose-associated activities. All nine *Trichoderma* isolates showed cellulose hydrolysis ≥30 mm, with four (1, 3, 27 and 38) reaching ≥35 mm across all three assays. Isolate 42 showed cellulose (41 mm), xylan (14 mm) and no guaiacol oxidation. *Fusarium* showed substrate-specific activity, with isolate 5 exhibiting cellulose hydrolysis (40 mm), 21 and 31 xylan hydrolysis (40–41 mm), and 12 and 44 guaiacol oxidation (41 mm). The crown rot pathogen *Fp* 46 showed 30, 25 and 19 mm for cellulose, xylan and guaiacol assays, respectively. *Clonostachys* showed moderate activity, except isolate 16 (cellulose hydrolysis, 40 mm; Fig. 4A).

**Fig. 3.**
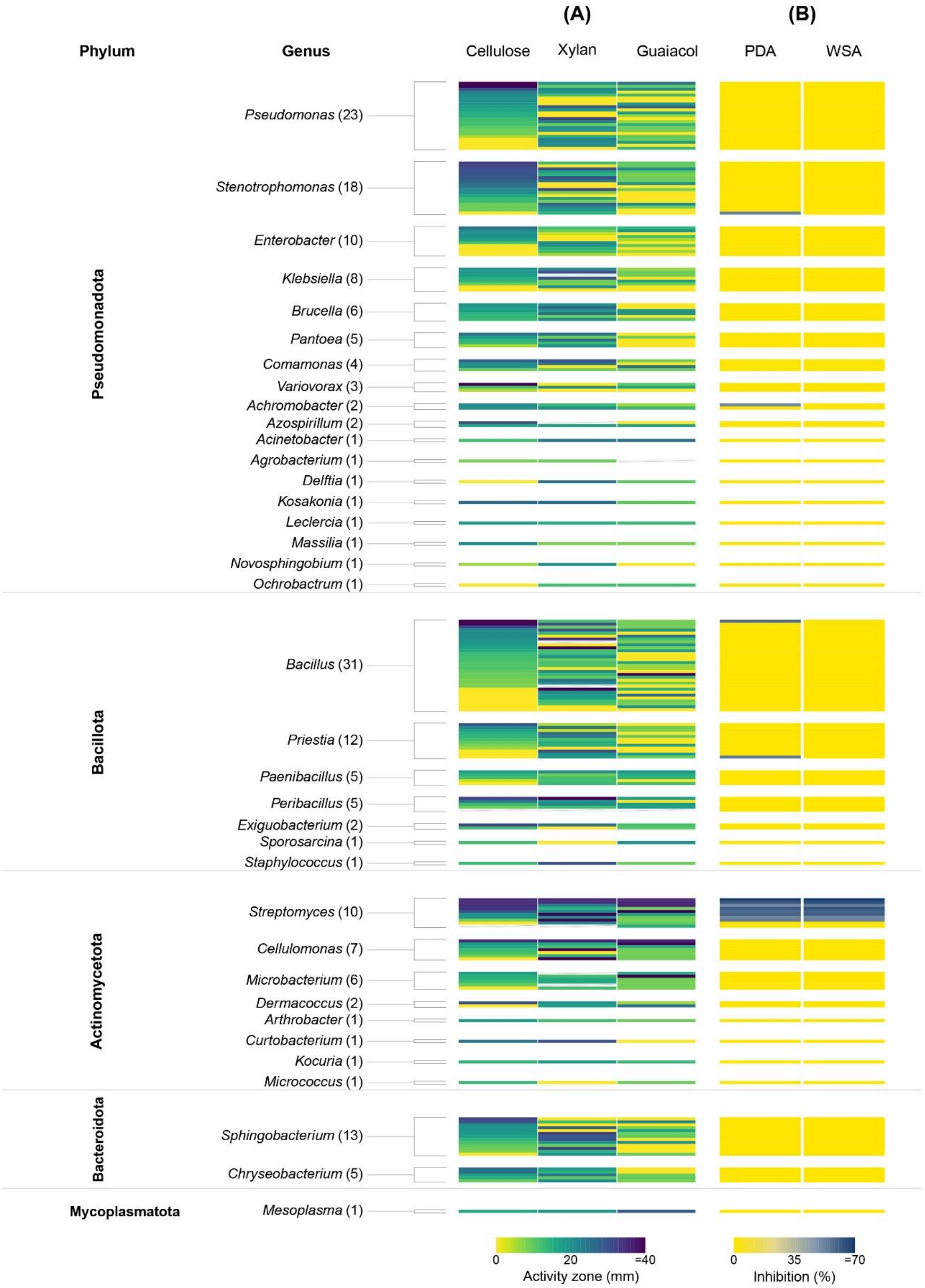
Plate-based assessment of 194 bacterial isolates showing (A) lignocellulose-associated activities, measured as activity-zone widths (mm) for cellulose and xylan hydrolysis and guaiacol oxidation, and (B) antagonism against *Fusarium pseudograminearum* at 25 °C on potato dextrose agar (PDA) and wheat stubble agar (WSA), expressed as percentage growth inhibition. Colour gradients represent mean values from five replicates.

**Fig. 4.**
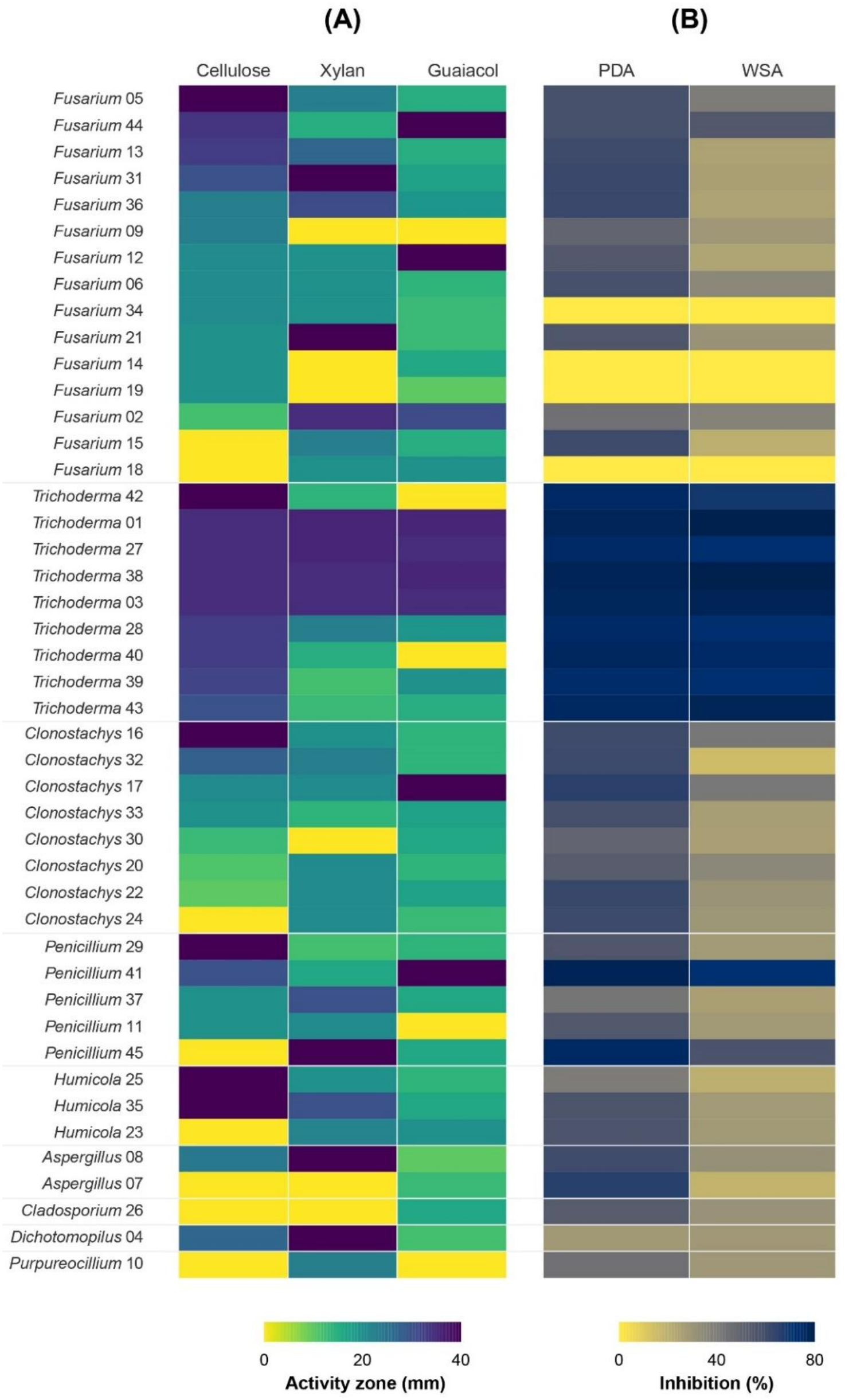
Plate-based assessment of 45 fungal isolates showing (A) lignocellulose-associated activities, measured as activity-zone widths (mm) for cellulose and xylan hydrolysis and guaiacol oxidation, and (B) antagonism against *Fusarium pseudograminearum* at 25 °C on potato dextrose agar (PDA) and wheat stubble agar (WSA), expressed as percentage growth inhibition. Colour gradients represent mean values from five replicates.

Genus-level recovery frequency was not significantly correlated with lignocellulose-associated activity in bacteria (Pearson’s *r* = −0.078, *P* = 0.655) or fungi (*r* = 0.389, *P* = 0.300). Less frequently recovered genera included both specialists and generalists (Figs. 3A and 4A; Figs. S1A and S1B). Of 36 selected isolates, 29 were specialists, predominantly targeting xylan in bacteria (7/16) and cellulose in fungi (6/13). The seven generalists were *Cellulomonas* 186b, *Streptomyces* 192b and 193b, and *Trichoderma* 1, 3, 27 and 38 (Figs. S1A and S1B). Despite their frequent recovery, *Fusarium* spp. exhibited predominantly substrate-specific lignocellulose-associated activities. Quantitative enzyme assays confirmed all seven plate-based generalists and 28 of 29 specialists (97% overall), except *Variovorax* 76b (Table S2).

### 3.4 Antagonism against Fusarium pseudograminearum

Antagonism against *Fp* varied among isolates and media, with fungi more frequently exhibiting strong inhibition (≥50%) than bacteria (Figs. 3B and 4B). Among fungi, mean inhibition declined from 56% on PDA to 38% on WSA, with the proportion of strong antagonists declining from 75% to 27%. These comprised all nine *Trichoderma* isolates, *Penicillium* 41 and 45, and *Fusarium* 44, with *Trichoderma* 38 showing the highest inhibition (88%). Among bacteria, 12 of 194 isolates (6%) showed strong inhibition on PDA, but only eight, all *Streptomyces*, maintained ≥50% inhibition on WSA (51–73%). At 30 °C, inhibition increased in all eight *Streptomyces* isolates and most fungi compared with 25 °C, with significant temperature-associated differences in bacteria (*P* = 0.0078) and fungi (*P* = 0.0093). *Trichoderma* 38 reached 92% inhibition, while isolate 3 increased from 78% to 90%. In contrast, *Trichoderma* 43 and *Penicillium* 45 showed reduced inhibition (Fig. 5).

**Fig. 5.**
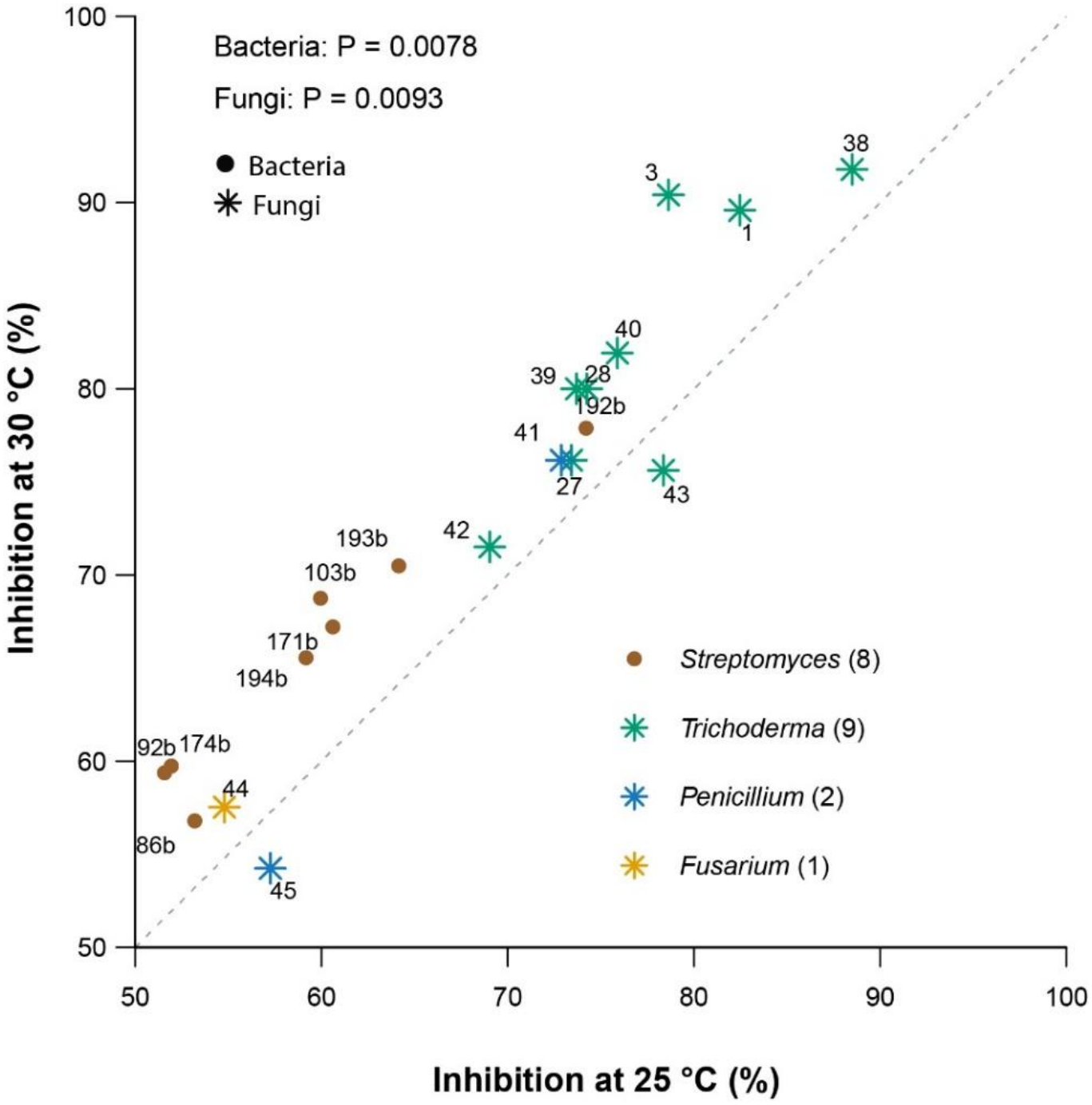
Growth Inhibition of *Fusarium pseudograminearum* by selected bacterial and fungal antagonists on wheat stubble agar at 25 and 30 °C. Each point represents the mean inhibition of five replicates per isolate. The dashed line indicates equal inhibition at both temperatures (1:1).

Elevated temperatures reduced mycelial growth in fungal isolates, although the 12 antagonists maintained greater relative growth than *Fp* at 40 and 50 °C (Fig. 6A). At 50 °C, *Trichoderma* isolates retained 34–53% of their control growth, compared with 21% for *Fusarium* 44 and 15% for *Fp*. Relative growth responses at 40 and 50 °C were positively correlated (Pearson’s *r* = 0.599, *P* = 0.031). Following heat exposure, fungal antagonists showed higher colony expansion rates than *Fp*, particularly after exposure to 50 °C (3.56– 7.60 vs 2.24 mm d⁻¹; Holm-adjusted *P* ≤ 0.0043). *Trichoderma* showed the strongest relative recovery, compared with 49% for *Fusarium* 44 and 35% for *Fp*. Relative recovery responses following exposure to 40 and 50 °C were positively correlated (*r* = 0.591, *P* = 0.033; Fig. 6B).

**Fig. 6.**
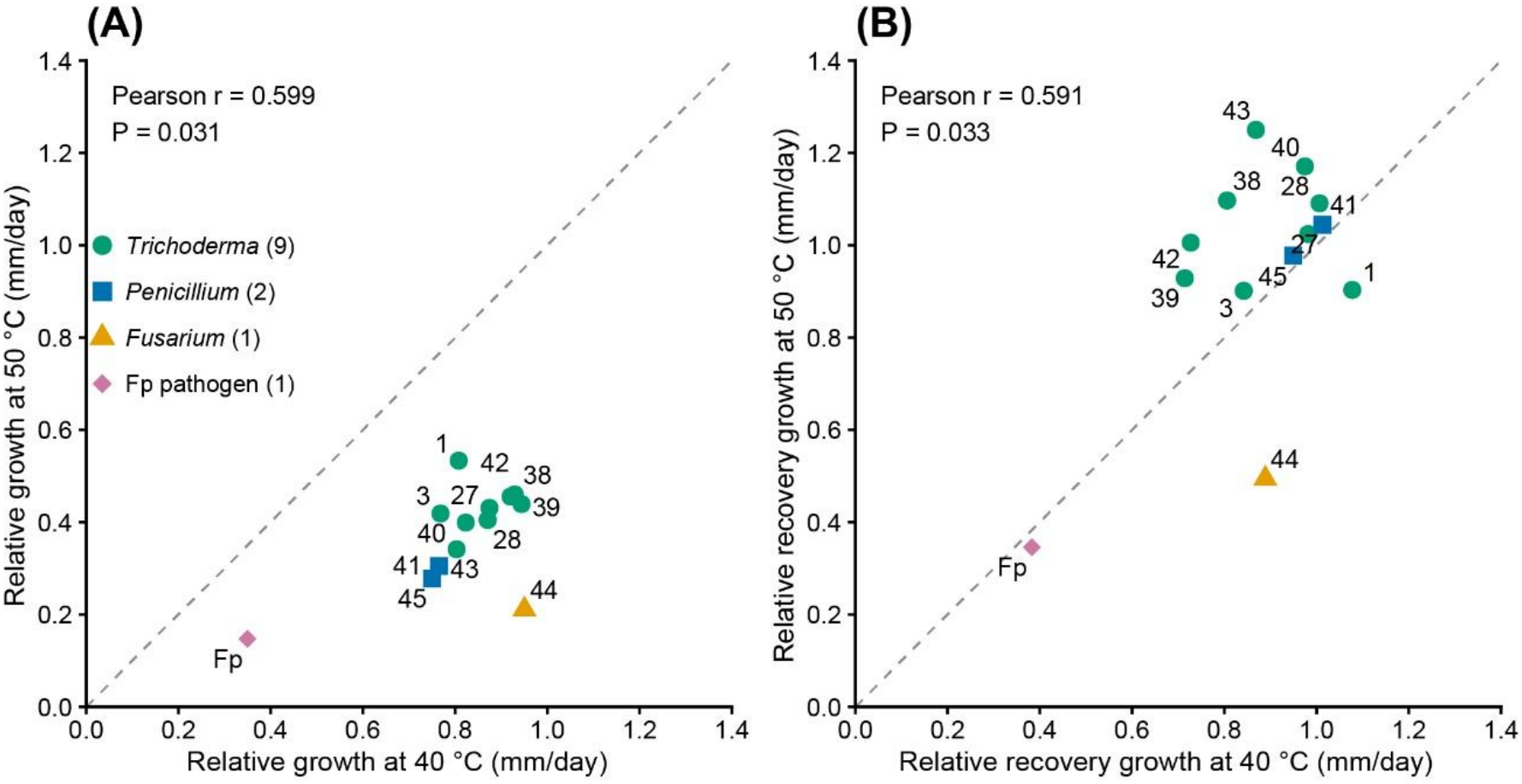
Relative mycelial growth of fungal antagonists and *Fusarium pseudograminearum* (*Fp*) on wheat stubble agar during heat exposure and subsequent recovery. Isolates were incubated at (A) 30, 40 and 50 °C for 3 d, followed by (B) 5 d at 30 °C to assess recovery. Each point represents the mean of five replicate plates per treatment. Pearson correlations compare isolate responses following exposure to 40 and 50 °C.

## 4. Discussion

### 4.1. Taxonomic diversity and selective recovery of culturable microorganisms

The greater bacterial than fungal recovery may reflect differences in growth rates, isolation media and morphology-based selection rather than their relative abundance in the original soil–stubble community, consistent with cultivation biases reported by Davis et al. (2005).

Greater recovery on nitrogen-supplemented wheat stubble agar suggests that residue-derived carbon and nutrient availability influenced cultivation success (Henriksen and Breland, 1999). Conversely, the absence of recovery following heat enrichment on Jensen’s agar and Sabouraud dextrose agar indicates that microbial recovery depended on the cultivation conditions applied. Although the effects of medium composition and selective treatments could not be distinguished independently, combining media with contrasting nutritional compositions provided a broader range of conditions for recovering culturable microorganisms.

The recovered bacteria represented four major phyla commonly associated with crop-residue decomposition: Pseudomonadota, Bacillota, Actinomycetota and Bacteroidota. Similar bacterial groups have been reported during wheat-straw decomposition, where community composition was associated with changes in residue chemistry and environmental conditions (Zhou et al., 2016; Guo et al., 2025). Gavande et al. (2021) further identified lignocellulose-associated enzyme activities and carbohydrate-active enzyme repertoires in a rice-straw-degrading consortium, particularly among Bacillota. All recovered fungi belonged to Ascomycota, predominantly *Fusarium* and *Trichoderma*, consistent with their associations with cereal residues (Ma et al., 2013). While previous community-level studies characterised microbial composition and associated functions, cultivation provided individual isolates for subsequent physiological characterisation. However, the absence of Basidiomycota and the dependence of recovery on cultivation conditions illustrate the incomplete representation of the original microbiome. Moreover, cultivation frequency cannot be equated with environmental abundance (Kurm et al., 2019).

Temporal differences in recovery from soil–stubble mixtures suggest changes in the culturable assemblage during incubation. The shift from predominantly Gram-negative isolates at Day 0 towards greater representation of Gram-positive bacteria at Day 98 resembles patterns reported during compost maturation (Ryckeboer et al., 2003; Fracchia et al., 2006), although composting and soil–stubble microcosms differ in their environmental conditions. The greater recovery of *Bacillus* and related genera at Day 98 may reflect differences in resource availability and growth characteristics as incubation progressed. Among fungi, both *Fusarium* and *Trichoderma* were recovered at Day 0 and Day 98, indicating their presence within the culturable assemblage at both sampling points, whereas contrasting recovery patterns among *Clonostachys* and *Humicola* suggest temporal differences in recoverable fungi. However, two sampling points and cultivation-based selection do not establish continuous persistence of individual strains, ecological succession or changes in environmental abundance.

Heat-enrichment conditions further influenced microbial recovery, particularly selecting Gram-positive bacteria such as *Streptomyces* and fungi such as *Trichoderma*. The preferential recovery of these genera may reflect survival of heat-resistant spores or conidia and reduced competition from heat-sensitive microorganisms, consistent with heat pretreatment used to recover spore-forming bacteria (Travers et al., 1987). Their recovery following heat enrichment at both sampling points suggests that heat-surviving propagules remained detectable during soil–stubble incubation. However, isolation-medium composition and antibiotic supplementation, particularly nalidixic acid in bacterial heat-enrichment treatments, may also have influenced recovery. Furthermore, subsequent incubation at 30 °C indicates survival following the applied heat pretreatments rather than sustained growth at elevated temperatures. Thus, selective cultivation broadened the recovery of microorganisms with differing survival characteristics, although their abundance and physiological performance under field conditions remain unknown.

### 4.2. Functional diversity and lignocellulose-degrading potential

The lack of significant association between genus-level recovery frequency and lignocellulose-associated activity, together with contrasting functional profiles among individual *Bacillus*, *Streptomyces*, *Trichoderma* and *Fusarium* isolates, supports isolate-level functional selection (Figs. 3A and 4A). These findings are consistent with reports of diverse lignocellulose-degrading populations (Wilhelm et al., 2019) and potential contributions of low-abundance taxa during composting (Meng et al., 2022), although cultivation frequency and environmental abundance are not directly comparable. Finn et al. (2018) also reported differential expression of genes associated with nutrient acquisition and plant-residue utilisation in *Streptomyces coelicolor*, supporting the relevance of this genus to residue decomposition.

Fungal isolates generally exhibited stronger lignocellulose-associated activities than bacteria, potentially reflecting differences in extracellular enzyme repertoires and hyphal growth (Chen et al., 2025; Zhu et al., 2025). However, considerable variation occurred within both microbial groups. Four *Trichoderma* isolates (1, 3, 27 and 38) and two *Streptomyces* isolates (192b and 193b) met the plate-based generalist criteria, exhibiting broad activity across cellulose hydrolysis, xylan hydrolysis and guaiacol oxidation assays. In contrast, individual *Bacillus* and *Fusarium* isolates exhibited stronger substrate-specific responses, rather than uniform functional profiles across their respective genera. These differences are consistent with variation in microbial resource-use strategies (Egli, 2010) and substrate utilisation among soil decomposers (Wilhelm et al., 2019). Although contrasting activity profiles suggest potential functional complementarity during residue decomposition, cooperation among isolates was not tested.

The high agreement between plate-based screening and quantitative enzyme assays supports sequential functional screening for identifying isolates with consistent lignocellulose-associated activities (Florencio et al., 2012; Singh et al., 2015). This approach provides isolate-level phenotypic evidence complementary to community-level molecular analyses. Nevertheless, cellulose and xylan hydrolysis and guaiacol oxidation represent activities measured under defined laboratory conditions, with guaiacol oxidation serving as an indirect indicator of lignin-associated oxidative potential. These assays do not establish decomposition of intact wheat stubble or the ecological contributions of individual isolates. Further evaluation on retained wheat stubble, including individual isolates and assembled microbial communities, is therefore needed to determine whether contrasting functional profiles translate into improved decomposition.

### 4.3. Medium- and temperature-dependent antagonism against *Fusarium pseudograminearum*

The recovery of both *Fusarium* and *Trichoderma* at Day 0 and Day 98 suggests opportunities for coexistence and potential interactions within the soil–stubble system. All nine recovered *Trichoderma* isolates demonstrated strong inhibition (≥50%) of *F. pseudograminearum* on wheat stubble agar at 25 °C, providing evidence of their antagonistic potential under the conditions tested. However, such interactions were not directly demonstrated within the soil–stubble microcosms. Previous studies have reported *Trichoderma*-mediated inhibition of *Fusarium* species (Schöneberg et al., 2015) and reduced *Fusarium* biomass on wheat straw by *Clonostachys rosea* (Kulik et al., 2024). In contrast, the absence of strong inhibition among our *Cladosporium*, *Dichotomopilus* and *Purpureocillium* isolates does not exclude other biocontrol mechanisms. For example, *Cladosporium cladosporioides* has reduced *Fusarium* reproduction on wheat straw under particular experimental conditions (Schöneberg et al., 2015), while *Purpureocillium lilacinum* has suppressed *F. graminearum* infection in wheat through induced resistance (Kimotho et al., 2024). These contrasting findings highlight the importance of strain-, pathogen- and assay-specific evaluation.

The greater frequency of strong antagonism among fungal isolates may reflect differences in substrate colonisation and competition for space and nutrients (Boddy and Hiscox, 2016). However, differences in inoculation timing between bacterial and fungal assays limit direct comparisons of antagonistic strength. Eight selected *Streptomyces* isolates maintained strong inhibition (≥50%) of *F. pseudograminearum* on wheat stubble agar, consistent with previous reports of antagonism by members of this genus (O’Sullivan et al., 2021). The contrasting inhibition observed on PDA and WSA further indicates that antagonistic performance depended on nutritional conditions, potentially through changes in microbial growth, resource competition or antifungal activity (Whipps, 1987; Zhao et al., 2022). Similarly, Lakhesar et al. (2010) demonstrated that nutrient availability influenced displacement of *F. pseudograminearum* from cereal residues by fungal antagonists. Although selected *Streptomyces* and *Trichoderma* isolates maintained strong inhibition across both media, the underlying mechanisms remain unresolved. Moreover, inhibition on wheat stubble agar does not establish pathogen suppression within field wheat stubble or reduced disease incidence (Lee et al., 2023).

Temperature-dependent changes in inhibition further indicate that antagonistic interactions are sensitive to environmental conditions. Greater inhibition at 30 °C than at 25 °C among most selected antagonists may reflect changes in antagonist growth, pathogen growth, resource competition or antifungal activity. Singh et al. (2009) similarly demonstrated that temperature and water potential influenced the displacement of *F. pseudograminearum* from cereal residues by fungal antagonists. However, the present study assessed inhibition at only two temperatures without manipulating water potential, limiting extrapolation to fluctuating field conditions. Further evaluation across a broader range of temperature and moisture conditions, including different stubble arrangements, is needed to determine the consistency of antagonistic performance.

The heat-exposure and recovery assays revealed variation among 12 selected fungal antagonists, which generally maintained greater relative growth during heat exposure and higher post-heat colony expansion rates than *F. pseudograminearum* (Fig. 6A and B). These differences indicate isolate-specific thermal responses under laboratory conditions and suggest that some antagonists may recover more readily following transient heating.

However, variation among isolates, including *Fusarium* 44, indicates that growth during elevated-temperature exposure and subsequent recovery are distinct physiological responses. Previous studies have similarly reported variation in thermal tolerance among *Trichoderma* isolates (Poosapati et al., 2014). Importantly, the antagonists and *F. pseudograminearum* were assessed separately during heat exposure and recovery, so their competitive interactions following heating were not established. Furthermore, the thermal recovery of bacterial antagonists was not assessed. Therefore, although the laboratory findings identify potentially useful traits for subsequent screening, their implications for microbial establishment, residue colonisation and pathogen suppression under field conditions remain untested.

## 5. Conclusion

This study demonstrated that combining contrasting isolation media, heat enrichment and functional screening can recover taxonomically and functionally diverse microorganisms associated with wheat stubble. Genus-level recovery frequency was not significantly associated with lignocellulose-related activity, highlighting the importance of isolate-level selection rather than taxonomic representation alone. Distinct specialist and generalist profiles, supported by quantitative enzyme assays, revealed variation in cellulose hydrolysis, xylan hydrolysis and guaiacol oxidation among bacterial and fungal isolates. Antagonistic activity against *Fusarium pseudograminearum* depended on nutritional conditions and temperature, while selected fungal antagonists exhibited greater post-heat recovery than the pathogen under laboratory conditions. Together, these findings provide a basis for selecting microorganisms with complementary functional profiles and stress-response characteristics for subsequent synthetic microbial community (SynCom) development. However, their performance in wheat stubble under field conditions and their capacity to suppress pathogen colonisation remain untested. Further testing of individual isolates and SynComs on wheat stubble under controlled and field conditions is needed to assess their potential to enhance stubble decomposition and suppress *Fusarium* crown rot in conservation agriculture.

## CRediT authorship contribution statement

Leela Rizal: Conceptualization, Methodology, Investigation, Formal analysis, Data curation, Visualization, Writing – original draft, Writing – review and editing. Simon Law: Supervision, Methodology, Writing – review and editing. Avinash Karpe: Methodology, Writing – review and editing. Katia Taylor: Resources, Writing – review and editing. Kristy Lam: Resources, Writing – review and editing. Vincent Nowak: Resources, Writing – review and editing. Tim Rhodes: Resources, Writing – review and editing. Mohamed Cassim Mohamed Zakeel: Resources, Writing – review and editing. Luke Barrett: Conceptualization, Methodology, Supervision, Resources, Project administration, Writing – review and editing. Susan Sprague: Conceptualization, Methodology, Formal analysis, Supervision, Resources, Funding acquisition, Project administration, Writing – original draft, Writing – review and editing.

## Acknowledgments

This research was supported by CSIRO. We thank Dr Zhi Zheng for providing the reference isolate of *Fusarium pseudograminearum*. We also thank Melanie Bullock, Liam Thammavongsa and Dr Lygie Esquirol for technical and experimental support, and Tony Swan for valuable guidance.

## Data availability

All 16S rRNA and ITS sequences generated in this study will be submitted to NCBI GenBank before publication. Phenotypic screening data, isolate metadata and analysis scripts will be made publicly available upon request.

---

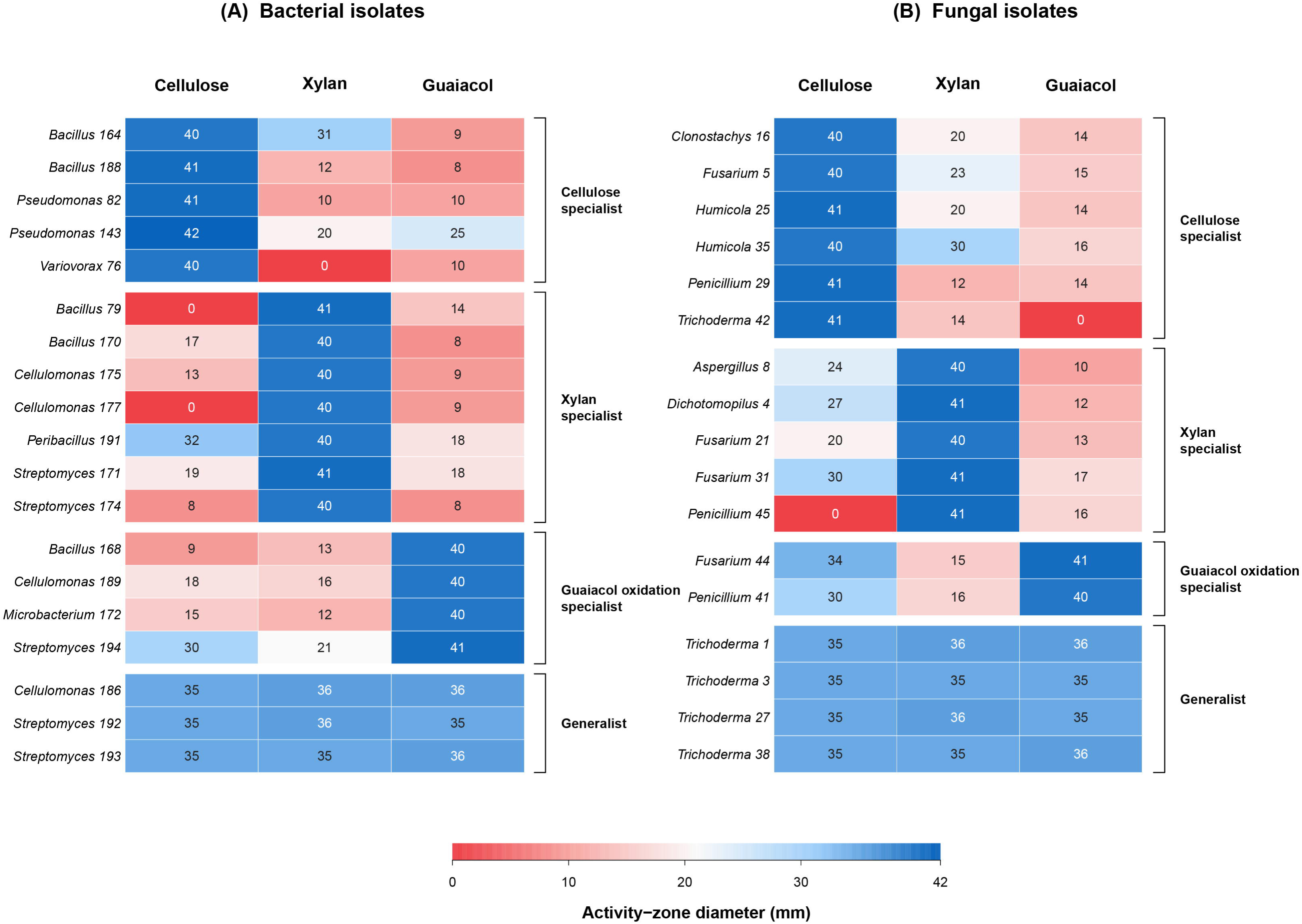

